# mixedEMAT: Combining explicit mutation annotated trees with Felsenstein pruning algorithm speeds up computation while retaining MCMC efficiency

**DOI:** 10.64898/2026.12.16.774674

**Authors:** Analisa Milkey, Nicola F. Müller

## Abstract

**Motivation:** Bayesian inference of phylodynamic parameters provides insight into the dynamics of infectious diseases; however, existing methods may not scale to large numbers of sequences due to computational inefficiency of likelihood calculations under the Felsenstein pruning algorithm. An alternative approach, Explicit Mutation Annotated Trees (EMATs), models mutation history explicitly and is extremely fast for sequences with low divergence but may slow down as sequences diverge. We introduce a new method that applies the pruning algorithm approach to parsimony informative sites and the EMAT approach to parsimony uninformative sites to leverage the EMAT speed advantages without its pitfalls.

**Results:** We introduce new mutation operators to sample mutation history for the parsimony uninformative sites. We demonstrate our method has considerable computational advantages over BEAST2 core, producing up to 18x speedup on empirical data. We also demonstrate that in most cases, MCMC efficiency is unaffected by the mutation operators.

**Availability and Implementation:** The approach is implemented in the mixedEMAT package, which is available as an open-source package for BEAST2 at https://github.com/amilkey1/mixedEMAT.

## Introduction

Bayesian phylodynamic methods provide insight into the dynamics of infectious diseases. While data availability has historically been a barrier to analysis, sequencing advances have resulted in the availability of massive datasets that are too large to be analyzed with traditional Bayesian methods.

Common methods use Markov chain Monte Carlo (MCMC) to sample from a model’s posterior distribution. Most Bayesian phylogenetic programs, including BEAST2 (Bouckaert et al., 2019), RevBayes (Höhna et al., 2016), and MrBayes (Ronquist et al., 2012), apply the Felsenstein pruning algorithm (Felsenstein, 1973, 1981), which computes the likelihood for a set of tip sequences by calculating simpler partial likelihoods for each internal node, conditioned on probabilities at its child nodes. At its advent, this algorithm represented a huge speedup from previous approaches that summed across all internal state histories and allowed likelihood-based methods to be used on real datasets. The BEAGLE library (Ayres et al., 2019; Gangavarapu et al., 2026) sped up calculations further and is integrated into most phylogenetic programs. However, the likelihood calculation is often still the computational bottleneck in Bayesian phylogenetic software.

It is difficult to parallelize MCMC as each state in the chain depends on the previous state. Parallelization approaches tend to focus on improving speed of a single chain or running multiple chains in parallel. For a single chain, data may be partitioned into subsets and likelihoods computed in parallel (Ayres et al., 2019; Gangavarapu et al., 2026); however, MCMC algorithms are not expected to demonstrate linear speedup with an increasing number of threads, and excessive threading may slow down algorithms as overhead costs dominate (Shao et al., 2026). Multiple chains may be run in parallel on independent nodes and the results combined to increase ESS values. However, parallelization is not free; running two chains in parallel requires double the computational resources of running one chain and may require substantial memory. In addition, all chains must burn in, which can be a lengthy process. It is therefore important to develop algorithms to speed up inference on a single chain to best exploit available resources.

Most Bayesian phylogenetic programs compress an alignment into site patterns to reduce the number of likelihood calculations. However, when an alignment has many missing bases, the number of patterns may not be much smaller than the number of sites in the alignment, resulting in a considerable amount of work for the likelihood function and adding to the computational bottleneck. Other speed improvements have been developed that reuse identical components of the likelihood (Kosakovsky Pond et al., 2004; Kobert et al., 2017), but these approaches have not been applied to most Bayesian phylogenetic software.

The Delphy (Varilly et al., 2026) program takes a drastically different approach, explicitly modeling mutation events rather than integrating them out in the Felsenstein pruning algorithm. Delphy extends the mutation-annotated trees presented in the UShER (Turakhia et al., 2021) program by explicitly assigning each mutation a time. Explicit Mutation Annotated Trees (EMATs) model mutations according to an Exponential process, so likelihood calculations may be computed as cheap Exponential functions. The EMAT approach is not an approximation as the likelihood may be calculated exactly for a given mutation history. The EMAT and Felsenstein approaches are expected to sample different posterior and likelihood distributions as the EMAT approach calculates the joint probability of the data and mutation history conditional on the model while the Felsenstein approach calculates only the probability of the data conditional on the model. However, parameter marginal posterior distributions are identical between both approaches if they use the same model. Delphy is extremely fast for datasets with few mutations but becomes slower as divergence between sequences and number of mutations increase. This may occur if an outgroup is included or if a viral outbreak has divergent clades. Delphy is also restricted to simple tree priors as complex priors may slow down its calculations considerably. Delphy analyses require many more MCMC steps than programs that use the Felsenstein approach, but the time per step is extremely fast, which can result in faster convergence. Hence, adding costly priors would increase the cost per step too much to make this tradeoff result in any speed increase.

We combine the Delphy EMAT approach with the standard Felsenstein approach in a user-friendly BEAST2 package, mixedEMAT. Parsimony-informative sites are modeled according to the Felsenstein likelihood, while parsimony-uninformative sites are modeled as EMATs and operated on by mutation-specific operators. This means the EMAT likelihood is used only for sites with few mutations, avoiding potential slowdowns that come with using the EMAT approach for sites with many mutations. We design mutation operators to be compatible with most BEAST tree operator proposals, so most tree proposals do not result in mutation histories inconsistent with sampled tips. Every rejected proposal requires a full prior recalculation, so this design is important for models with expensive tree priors. We model constant sites with missing data as EMATs, reducing the computational burden that comes with lack of pattern compression on these sites under the Felsenstein likelihood. We also implement a subtree pattern likelihood approach that restricts site pattern search to subtrees to improve pattern compression (e.g. Kosakovsky Pond et al. (2004), Kobert et al. (2017)). Our new approach therefore capitalizes on the strengths of the EMAT approach while avoiding its pitfalls and allows considerable speedup relative to BEAST2 core. The approach is also flexible in that it is compatible with most existing BEAST2 models and operators. The package is implemented in BEAST2 (Bouckaert et al., 2019) in the open source mixedEMAT package available from https://github.com/amilkey1/mixedEMAT.

## Methods

We split an alignment into parsimony informative and parsimony uninformative sites. We define parsimony uninformative as singleton sites. Parsimony informative sites and constant sites containing no unknowns are routed into the BEAST2 core functions, and the Felsenstein pruning algorithm (Felsenstein, 1973, 1981) is used to calculate the likelihood. Parsimony uninformative sites are routed into the mixedEMAT package, where they can be sampled by mutation operators, and the EMAT likelihood is used. Constant sites with missing data are routed to the mixedEMAT package, while variable sites with missing data are routed to the BEAST2 core functions. For the EMAT sites, a mutation is initialized on every derived tip halfway between the tip and its parent. We route constant sites without missing data into the BEAST2 core functions as there is little cost to doing so, with at most 4 new pattern calculations. This may benefit datasets with high numbers of mutations at constant sites.

The posterior probability of an EMAT is

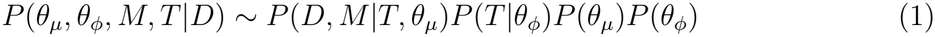

where *θ*_*µ*_ is the set of evolutionary model parameters, *θ*_*ϕ*_ is the set of transmission model parameters, *T* is the tree, *M* is the mutation history, and *D* is the alignment. *P* (*θ*_*µ*_) is the prior probability of the evolutionary model parameters, *P* (*θ*_*ϕ*_) is the prior probability of the transmission model parameters, *P* (*T* |*θ*_*ϕ*_) is the prior probability of the tree, *P* (*D, M* |*T, θ*_*µ*_) is the likelihood, and *P* (*θ*_*µ*_, *θ*_*ϕ*_, *M, T* |*D*) is the posterior. We define the likelihood in the supplement.

Each proposed state is accepted according to the Metropolis acceptance ratio. We include the Hastings ratio (Hastings, 1970) to preserve detailed balance of forward and reverse moves. To account for changes in the number of mutations in proposals, we also include a Jacobian term |**J**|. These terms are derived in the supplement. Where *α* is the acceptance ratio and ^*′*^ denotes the proposed move:

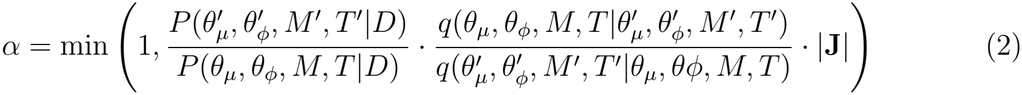

## Mutation Operators

For all operators, mutation time is sampled from a Uniform distribution with bounds equaling the gap created by the nearest mutations on the branch. All operators operate on a single site. ‘Compensating mutation’ means the reverse of a mutation in question (for example, the compensating mutation of a mutation that starts in A and ends in C is one that starts in C and ends in A). ‘Equivalent mutations’ means two mutations start and end in the same state. Timing of these mutations may be different. ‘Back and forth’ means a pair of mutations starts and ends in the same state (for example, mutation one starts in A and ends in C, and mutation two follows mutation one and starts in C and ends in A).

*Time Operator* – The time of a mutation is resampled (Fig. 1a).

**Figure 1:**
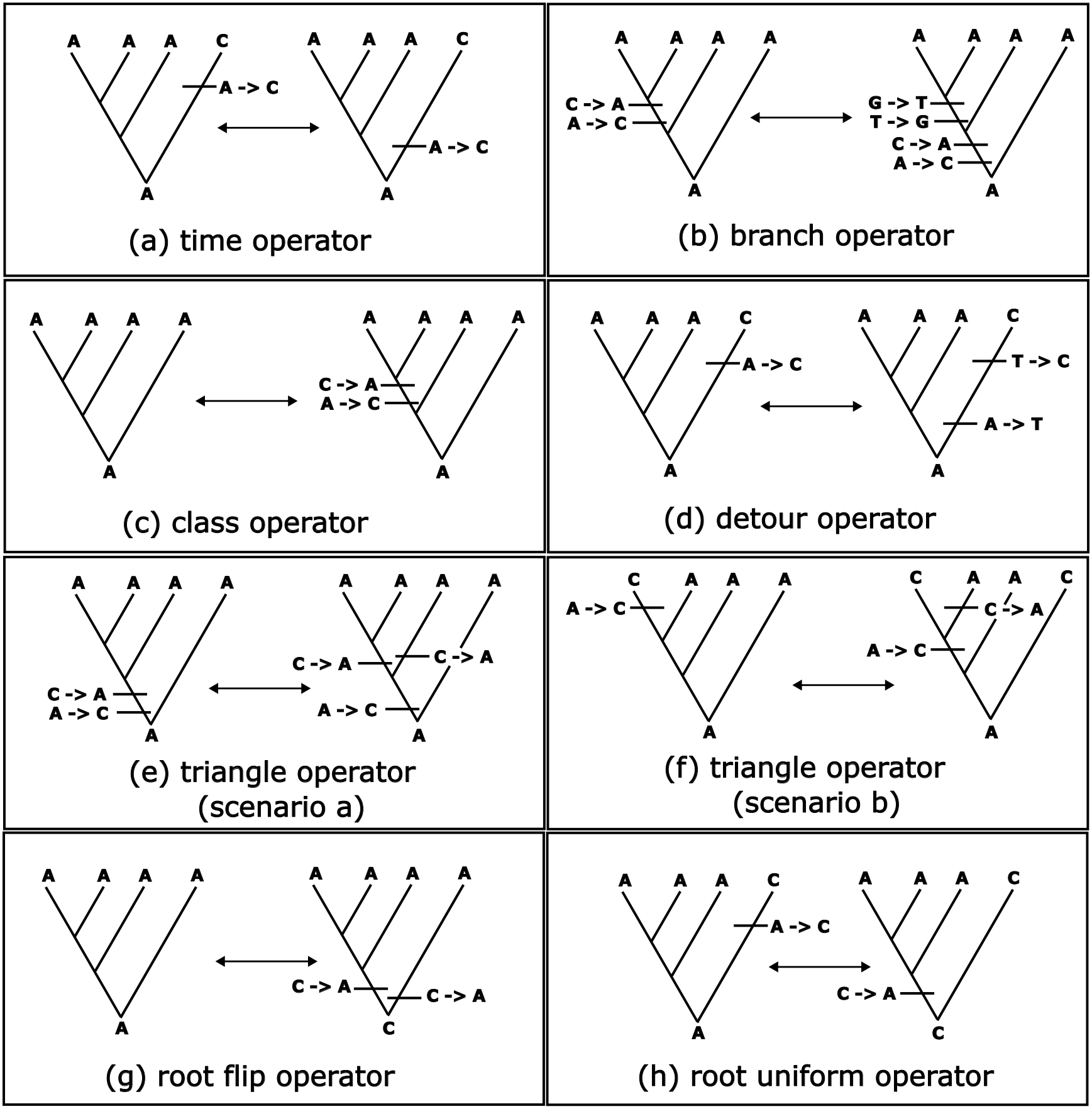
Mutation operator schematic. All operators show proposals for a single site.

*Branch Operator* – Sites are classified as ‘high’ (2 or more mutations) or ‘low’ (0 or 1 mutation(s)) sites. A back-and-forth mutation pair is added to a high class site or removed from a site with at least 4 mutations (Fig. 1b). The intermediate state is resampled randomly.

*Class Operator* – A site is moved between classes through the addition or removal of a back-and-forth mutation pair using the same mechanism as the branch operator (Fig. 1c).

*Detour Operator* – A single mutation is split into two mutations, and the intermediate state is resampled randomly. Alternatively, a pair of mutations where the first mutation’s end state is the same as the second mutation’s start state and the first mutation’s start state is different from the second mutation’s end state is merged into a single mutation that starts in the first mutation’s start state and ends in the second mutation’s end state (Fig. 1d).

*Triangle Operator* – A mutation on a parent branch is moved to the parent’s child branches, or equivalent mutations are removed from two child branches, and a mutation is placed on the parent branch (Fig. 1e). Alternatively, a mutation is moved from a child branch to a parent branch, and a compensating mutation is placed on the child’s sister branch (Fig. 1f).

*Root Flip Operator* – The root state is resampled, and equivalent mutations starting in the new root state and ending in the original root state are placed on both children of the root. Alternatively, equivalent mutations on the root’s children are removed, and the root state is flipped to the end state of those mutations (Fig. 1g).

*Root Uniform Operator* – A mutation on a root’s child is removed, and a compensating mutation is added to the other child. The root state is flipped to the compensating mutation’s starting state (Fig. 1h).

### Subtree Pattern Likelihoods

To further improve speed, we implement subtree likelihoods, similar to the approaches used in Kosakovsky Pond et al. (2004) and Kobert et al. (2017). This approach is implemented in the Felsenstein likelihood functions and may be combined with mixedEMAT. First, we traverse through the tree. On each node, we note for each pattern between that node and the tips whether all tips have the same character. If they do have the same character, we do not treat the likelihood partials differently between them. If they do differ, we say a pattern is activated. From the first instance where a pattern becomes active, we treat the likelihood partials of that pattern separately as we traverse the tree from tips to root. This reduces the number of matrix vector multiplications needed at each node in a tree. Combined with the EMAT likelihood on constant sites, this reduces the number of patterns one has to keep track off in the subtree patterns likelihood. Further, we keep track of the consensus sequences at individual nodes and can use them to compute distance between edges. This can be used for the proposals in the TargetedBeast BEAST2 package (Bouckaert et al., 2025), reducing the overhead of those proposals.

Lastly, we add improvements to how the number of lineages in BEAST2 is computed that are shipped with mixedEMAT and dramatically reduce the cost of the coalescent likelihood calculation.

### Empirical Datasets

We obtained the following empirical datasets from Pathoplexus for analyses: MPOX1, MPOX2, SARS, West Nile Virus (WNV), H3N2, Ebola, measles. The MPOX2 dataset contains two distinct clades that diverged before 2022, while the MPOX1 dataset contains samples from one of those clades. Datasets were chosen to cover a range of divergence levels (Table 1). For longer analyses, we subsampled datasets to 250 sequences in order to compare mixedEMAT analyses to BEAST2 core analyses within a reasonable amount of time.

**Table 1:** Empirical datasets.

| **Dataset** | **Sequences** | **Sites** | **Patterns** | **Constant sites (incl. unknowns)** | **EMAT patterns** | **Felsenstein patterns** | **Patterns with unknowns** |
|---|---|---|---|---|---|---|---|
| MPOX1 | 586 | 197209 | 41648 | 187417 | 40896 | 752 | 41557 |
| MPOX2 | 733 | 195755 | 1696 | 194385 | 1284 | 412 | 942 |
| SARS | 1000 | 28707 | 3335 | 25386 | 1917 | 1418 | 776 |
| WNV | 1000 | 11029 | 5039 | 6154 | 806 | 4233 | 2714 |
| H3N2 | 1000 | 1701 | 743 | 975 | 215 | 528 | 76 |
| Ebola | 1000 | 18959 | 6895 | 17078 | 5047 | 1848 | 6895 |
| MPOX1 | 250 | 197209 | 16071 | 187802 | 15692 | 379 | 15997 |
| MPOX2 | 250 | 195755 | 633 | 195054 | 468 | 165 | 287 |
| SARS | 250 | 28707 | 1177 | 27313 | 750 | 427 | 229 |
| WNV | 250 | 11029 | 3092 | 7238 | 551 | 2541 | 1183 |
| H3N2 | 250 | 1701 | 407 | 1288 | 203 | 204 | 28 |
| Ebola | 250 | 18959 | 1782 | 18210 | 1224 | 558 | 1545 |
| Measles | 985 | 450 | 31 | 424 | 17 | 14 | 5 |
| Measles | 985 | 14859 | 1262 | 14221 | 908 | 354 | 842 |

All datasets contained 1000 sequences before subsampling except MPOX2, MPOX1, and Measles. The MPOX2 dataset contained samples collected in the US over a few years and was reduced to 733 sequences after multiple rounds of filtering for high coverage and low N content. It can be found at https://github.com/amilkey1/mixedEMAT-scripts/tree/main/data. The H3N2 dataset contained samples collected in the US over a few years and can be found at https://doi.org/10.55876/gis8.261216qk. The WNV dataset contained samples collected worldwide over several decades and can be found at https://doi.org/10.62599/PP_SS_5347.1. The MPOX1 dataset contained samples collected worldwide over less than a year and can be found at https://github.com/amilkey1/mixedEMAT-scripts/tree/main/data. The Ebola dataset contained samples collected from the 2014 outbreak in west Africa and can be found at https://doi.org/10.62599/PP_SS_5380.2. The SARS dataset contained samples collected worldwide over several years and can be found at https://github.com/amilkey1/mixedEMAT-scripts/tree/main/data. The measles dataset contained samples collected in the US over 2 years and can be found at https://doi.org/10.62599/PP_SS_5314.1. The 450-site measles dataset contained only the N450 region of the virus.

### Speed Comparisons

We compared the speed of mixedEMAT to the speed of BEAST2 core on the empirical datasets in Table 1. We sampled each dataset using BEAST2 core and the mixedEMAT package for 1 million iterations. We calculated speedup as the time for BEAST2 core to sample 1 million iterations divided by time for mixedEMAT to sample 1 million iterations. We used the sampling rate reported at the 1 millionth iteration rather than the wall clock time to 1 million samples to avoid bias from startup costs. We did not assess convergence for these analyses as we used the same proposals between the comparisons. We did not include Delphy in our comparisons because Delphy is less flexible than mixedEMAT and is restricted to simpler tree models; for speed comparison, we only evaluated the comparable programs mixedEMAT and BEAST2 core.

### Metrics To Assess MCMC Operator Interference

While the speed analyses compared raw time for each program to sample 1 million iterations, these analyses did not assess convergence or interactions of mutation operators with tree operators. To assess whether mixedEMAT operators affected MCMC mixing, we compared tree operator acceptance rates between BEAST2 core and mixedEMAT analyses. We sampled each 250 taxon empirical dataset for 100 million iterations across both programs. We compared acceptance rates for tree topology and height operators as well as ESS values for shared parameters across programs.

### Approximation Tests

While mutation operators are required to sample mutation history and accurately sample marginal posterior distributions, for low-divergence datasets, the highest-probability mutation history is often close to the starting state, with one mutation on each derived tip branch per site, placed halfway between parent and child branch. To assess the practicality of using mixedEMAT on the fixed initial mutation history, we performed analyses using mixedEMAT without any mutation operators. We sampled the MPOX1, SARS, WNV, and Ebola 250 taxon datasets for 100 million iterations and compared ratios of tip branch lengths and other parameters estimated from no-operator analyses to the comparable analyses performed with operators in the Metrics to Assess MCMC Operator Interference section.

It is common to subsample sequence data to only single nucleotide polymorphic (SNP) sites to make computation more feasible, particularly when analyzing bacterial pathogens (Leaché et al., 2017; Suissa et al., 2024). While this may improve speed, it may also introduce bias in branch lengths and other parameters of interest, such as phylodynamic parameters. To demonstrate the advantages of using mixedEMAT on the complete datasets over SNP-only datasets, we sampled SNP-only sites from the MPOX1, SARS, WNV, and Ebola 250 taxon datasets for 100 million iterations and compared ratios of tip branch lengths estimated from SNP-only analyses to the analyses performed on whole genomes in the Metrics to Assess MCMC Operator Interference section.

## Results

### mixedEMAT improves computational speed

We first investigated how much mixedEMAT can improve computational speed by comparing sampling time at 1 million iterations for mixedEMAT, BEAST2 core, and mixedEMAT combined with the subtree likelihood implementation. mixedEMAT demonstrated considerable speedup on most datasets analyzed (Fig. 2). Speedup for the datasets without the subtree likelihood was as follows, with numbers of sequences or sites following dataset names to distinguish different sizes of datasets: MPOX1-586, 18.14; SARS-1000, 1.94; Ebola-1000, 2.26; H3N2-1000, 1.58; MPOX2-733, 3.06; WNV-1000, 1.43; MPOX1-250, 14.13; SARS-250, 1.40; Ebola-250, 2.61; H3N2-250, 1.47; MPOX2-250, 1.76; WNV-250, 1.03; Measles-450, 3.17; Measles-985, 4.01. Speedup generally increased as a higher percentage of patterns were routed into the EMAT functions relative to the core functions. Speedup was also greater for datasets with more sequences and more sites (Fig. 2, S1b), indicating mixedEMAT’s speed advantages grow with larger amounts of data. Speedup correlated positively with fraction of site patterns containing unknowns (Fig. S1a) due to lack of pattern compression for datasets with many unknowns.

**Figure 2:**
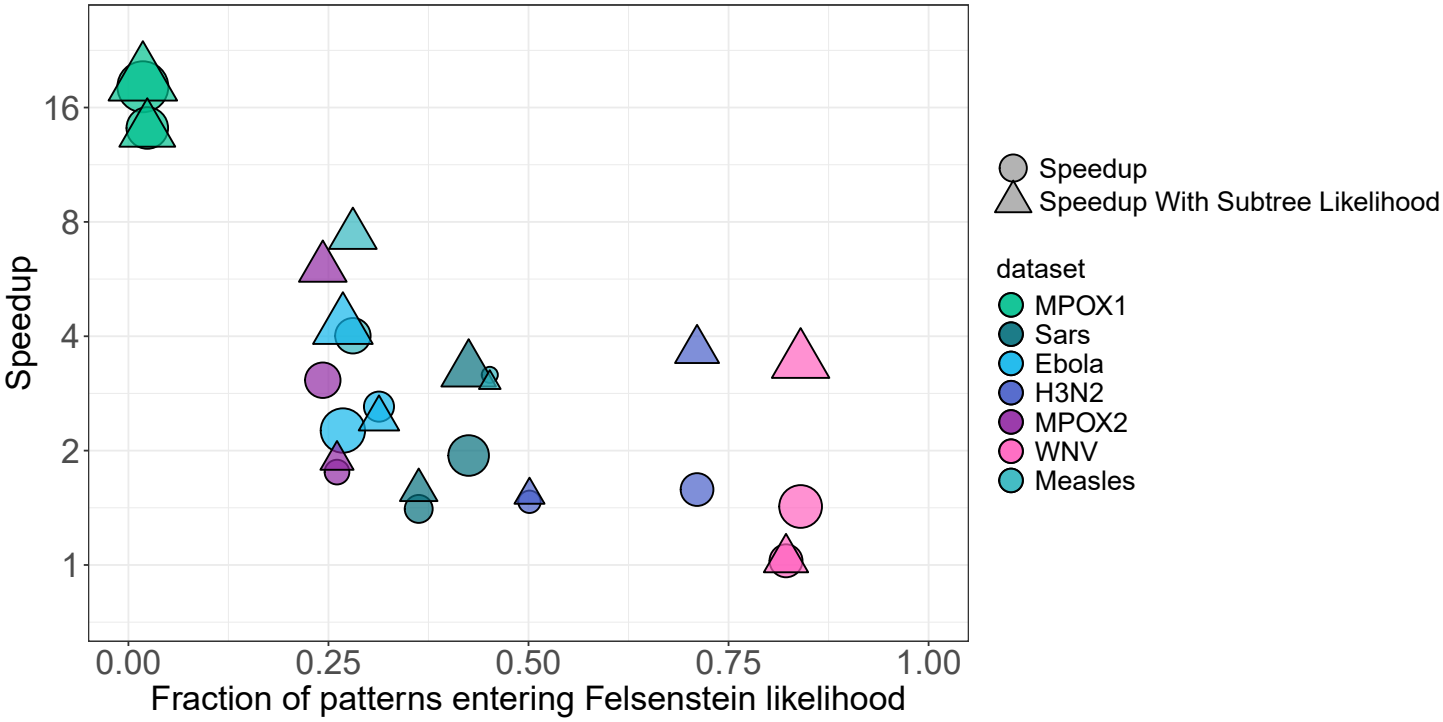
Speedup vs fraction of patterns entering Felsenstein likelihood functions. Speedup calculated as seconds for BEAST2 core to sample 1 million iterations divided by seconds for mixedEMAT to sample 1 million iterations. 1 represents equal speed between programs. Point color corresponds to dataset. Size of points correlates with number of sequences and patterns in dataset. Circles correspond to analyses performed with mixedEMAT; triangles correspond to analyses performed with mixedEMAT and subtree likelihood implementation.

Most datasets showed further speed improvement with the subtree likelihood inclusion, especially larger datasets (Fig. 2). Speedup for the analyses using mixedEMAT plus the subtree likelihood implementation was as follows: MPOX1-586, 18.82; SARS-1000, 3.25; Ebola-1000, 4.23; H3N2-1000, 3.67; MPOX2-733, 6.05; WNV-1000, 3.44; MPOX1-250, 13.92; SARS-250, 1.57; Ebola-250, 2.43; H3N2-250, 1.53; MPOX2-250, 1.89; WNV-250, 1.03; Measles-450, 3.02; Measles-985, 7.38.

### mixedEMAT does not affect convergence on most datasets

The Delphy program requires many more iterations to converge than BEAST because each iteration is small and cheap. To assess if mixedEMAT suffers from the same problem, we compared acceptance rate of tree operators and ESS values for shared parameters between mixedEMAT and BEAST2 core. Mutation operators did not impose a penalty on tree operators as tree operator acceptance rates were nearly identical between mixedEMAT and BEAST2 core (Fig. 3a). Operator acceptance rates scaled by tuning parameter value were also nearly identical between programs (Fig. 3b). mixedEMAT reached similar ESS values to BEAST2 core for the majority of datasets analyzed (Fig. 3c, 3d), indicating programs mixed at similar rates. ESS values were considerably lower for most parameters under mixedEMAT relative to BEAST2 core on the WNV dataset (Fig. 3c, 3d). This is likely because the WNV trees consist of two divergent clades separated by long branches. Burn-in may be long for this topology as the two long branches accumulate mutations and reach stationarity.

**Figure 3:**
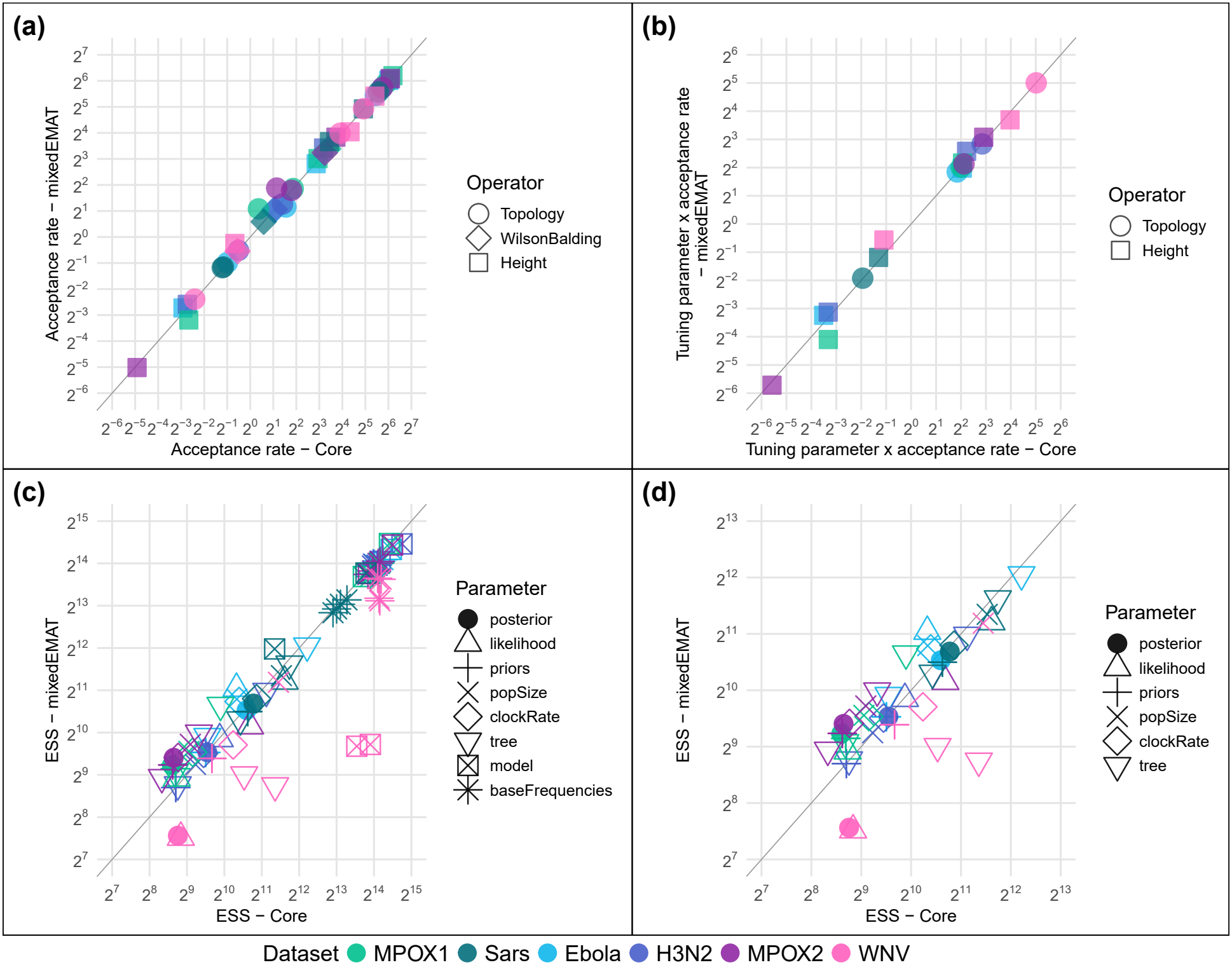
Comparison of operator acceptance rates (a, b) and ESS values (c, d) between mixedEMAT (y axes) and BEAST2 core (x axes). X axes represent (a) BEAST2 core parameter acceptance rate, (b) BEAST2 core parameter acceptance rate x tuning parameter, (c) BEAST2 core ESS for all parameters shared between BEAST2 core and mixedEMAT, and (d) BEAST2 core ESS for most important parameters shared between BEAST2 core and mixedEMAT. Y axes represent comparable values for mixedEMAT. Points are colored by dataset. Shapes correspond to operator or parameter. Diagonal lines represent equality between programs.

### Inference on SNPs only biases results

We also assessed how accurately mixedEMAT samples parameter distributions under two approximation approaches: performing mixedEMAT analyses without mutation operators and performing mixedEMAT analyses on SNP-only data. mixedEMAT analyses performed without mutation operators produced very similar results to analyses performed with mutation operators for the Ebola, SARS, and MPOX1 datasets as *log*2 ratios of tip branch lengths were distributed around 0 (Fig. 4a), and tree length, tree height, clock rate, and population size distributions were nearly identical between analyses (Fig. S2a). The WNV dataset showed larger differences in no-operator vs operator analyses as the distribution of tip branch length ratios had a wide range (Fig. 4a), and tree length and tree height were smaller for the no-operator analyses than for the analyses with operators (Fig. S2a). This means the initial mutation state for the WNV dataset was far from the stationary state, and fixing mutation history to the starting state produced biased distributions.

**Figure 4:**
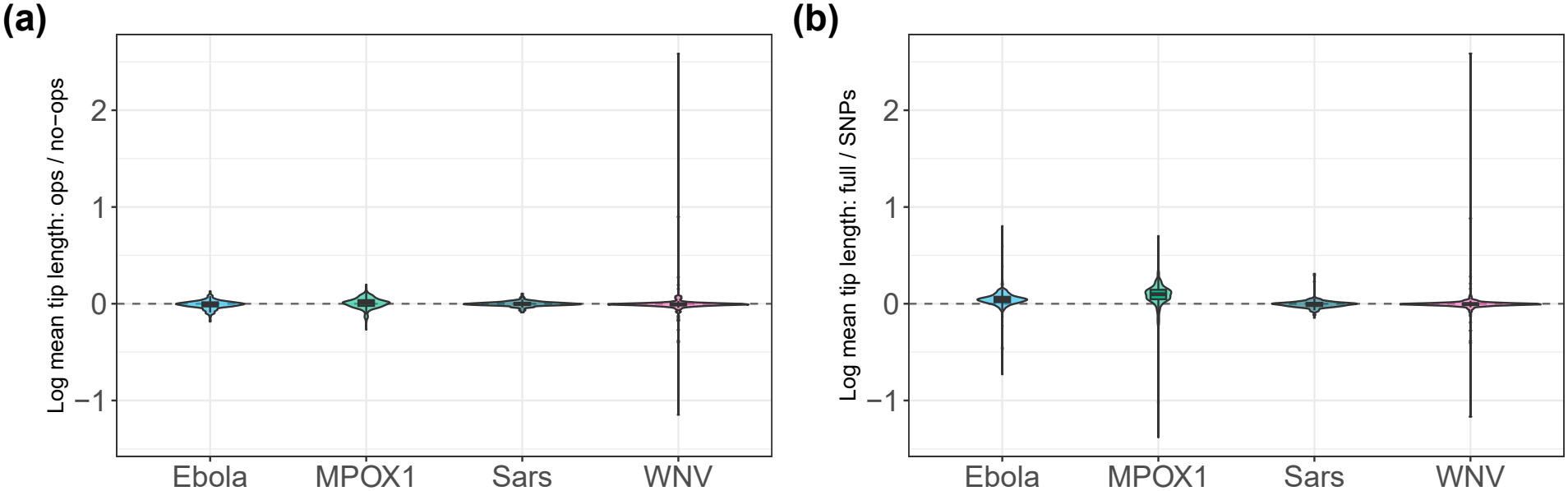
Violin plots of *log*2 ratio of tip branch lengths for full genome mixedEMAT analyses to a) mixedEMAT analyses without operators and b) SNP-only mixedEMAT analyses. Dashed lines represent equality.

SNP-only analyses showed differences in tip branch lengths relative to complete analyses for the Ebola and MPOX1 datasets as *log*2 ratios of tip branch lengths were distributed above 0, with a wide range (Fig. 4b). The distribution of tip branch length ratios for the SNP to complete SARS data was centered around 0, indicating consistency between SNP-only and complete data analyses, though the range was larger than the comparable range of ratios for the no-operator vs operator SARS analyses (Fig. 4b). The WNV distribution of tip branch length ratios was similar to the SNP-only vs complete data distribution (Fig. 4b).

Clock rates were also higher for all SNP-only analyses, even when corrected by number of SNP sites divided by total number of sites in the genome (Fig. S2). Tree heights, tree lengths, and population sizes were lower for SNP-only analyses than complete genome analyses, with the exception of WNV, where tree height and length were higher for SNP-only analyses (Fig. S2). This demonstrates that if branch lengths are a parameter of interest, it is better to use complete genomes than to restrict the data to SNP-only sites for the purpose of speeding up an analysis. The speed benefits of mixedEMAT make analyses on complete genomes more feasible.

## Discussion

We demonstrated mixedEMAT produces parameter estimates comparable to BEAST2 core (Fig. S5) and may speed up analyses considerably (Fig. 2). We also demonstrated mutation operators do not negatively impact acceptance rates of BEAST2 core operators (Fig. 3) and that running mixedEMAT without any mutation operators produces results closer to analyses with mutation operators than analyzing SNP-only datasets with mutation operators (Fig. 4). This makes mixedEMAT ideal for performing large-scale analyses. In particular, mixedEMAT is beneficial for datasets with large numbers of sequences and sites (Fig. S1b) and high percentages of site patterns with unknowns (Fig. S1a) because the Felsenstein pruning algorithm may be unable to take advantage of pattern compression for those sites.

mixedEMAT’s speedup correlates positively with the fraction of patterns entering the EMAT functions (Fig. 2). This means speed improvements are somewhat limited for datasets where few patterns enter the EMAT functions, no matter how fast the EMAT functions are. For example, we found relatively little speedup for the WNV datasets without the subtree likelihood implementation because fewer than 20% of patterns entered the EMAT functions. While mixedEMAT was faster per million samples than BEAST2 core on the WNV datasets, mixedEMAT’s ESS values were considerably lower than BEAST2 core’s for the 250 sequence dataset (Fig. 3c, Fig. 3d). This is likely because the WNV trees contain two divergent clades separated by long branches. mixedEMAT only initializes mutations at derived tips, so internal branches are always initialized with zero mutations. For the WNV dataset, the stationary mutation state for the long internal branches is relatively far from the zero-mutation starting state, so burn-in time may be long. This is supported by shorter tree lengths for WNV analyses without mutation operators (Fig. S2a); the likelihood cannot explain long internal branch lengths when internal branches have 0 mutations. Speeding up burn-in in such cases remains an area for future work.

Most datasets also showed speed improvements with the subtree likelihood implementation, with larger datasets showing more improvement (Fig. 2). The subtree likelihood implementation only affects sites entering the BEAST2 core functions, so speedup from this implementation is limited on datasets such as MPOX1 that have a high proportion of sites entering the EMAT functions (Fig. 2). In these cases, overhead from other costs dominates. Such datasets already demonstrate high speedup from the EMAT functions.

We demonstrated subsampling alignments to SNP-only sites may result in biased parameter estimates (Fig. 4b, Fig. S2). This result highlights the need for programs such as mixedEMAT that allow faster sampling on full datasets to avoid parameter bias. This is particularly applicable in bacterial phylogenomics, where subsampling to SNP-only sites is common practice (e.g. Taouk et al. (2025)).

With the development of Delphy (Varilly et al., 2026), which is extremely fast on low-divergence datasets, why use mixedEMAT? Delphy is limited to simple tree priors and slows down considerably as sequences diverge (Fig. S3). Delphy also uses custom tree operators that may not be easily compatible with other models. mixedEMAT can be combined with most existing BEAST2 models and operators to sample complex models. In addition, while mixedEMAT shows smaller speedup relative to BEAST2 core on datasets that contain few sites that are routed into the EMAT functions, there should be little penalty to using mixedEMAT in these cases, as performance becomes comparable to BEAST2 core. Delphy, on the other hand, may perform considerably more slowly on these datasets as it does not have the option to route sites to the Felsenstein likelihood (Fig. S3). Recent BEAST developments allowing for efficient MCMC proposals (Müller and Bouckaert, 2020; Bouckaert, 2022; Bouckaert et al., 2025; Baele et al., 2025) may be combined with mixedEMAT without any further package development to produce even more speedup.

Further areas of exploration include increasing the proportion of site patterns that enter the EMAT functions to raise the mixedEMAT speedup ceiling. Sites that are variable and contain unknown bases are currently routed to the Felsenstein likelihood because routing them to the EMAT functions would increase mutation operator complexity. Allowing operators to handle sites with one derived tip and unknowns could improve speed for datasets that currently route a small percentage of site patterns to the EMAT functions. For example, the 250 sequence WNV dataset contains 125 patterns that have a single derived tip and at least one unknown. These 125 patterns make up just 127 sites, meaning BEAST2 core compresses very few of these sites into patterns. Routing these patterns to the EMAT functions may improve performance on this dataset.

Overall, we provide a new BEAST2 package that is compatible with existing BEAST2 models and operators, is straightforward to use, and shows considerable speed improvements on a variety of empirical datasets.

## Supplementary Material

Supplementary material is available at XXX.

## Data Availability

mixedEMAT is available at https://github.com/amilkey1/mixedEMAT. Scripts for empirical and simulation analyses can be found at https://github.com/amilkey1/mixedEMAT-scripts.

## Acknowledgements

Claude Code was used to assist in code writing and debugging. All code and results were checked by the authors. All text was written and revised solely by the authors. This study was supported by an NIH NIGMS award R35 GM160163 to NFM. NFM and AM are funded by GM160163.

## Supplement

### Speed

We compared speedup vs fraction of site patterns that contain unknowns and speedup vs size of dataset for the datasets analyzed in Fig. 2. There was a positive relationship between fraction of patterns containing unknowns and speedup as BEAST2 core may be unable to take advantage of pattern compression for datasets with many unknowns (Fig. S1a). There was also a positive relationship between size of dataset and speedup; mixedEMAT got faster relative to BEAST2 core as size of dataset increased (Fig. S1b).

**Figure S1:**
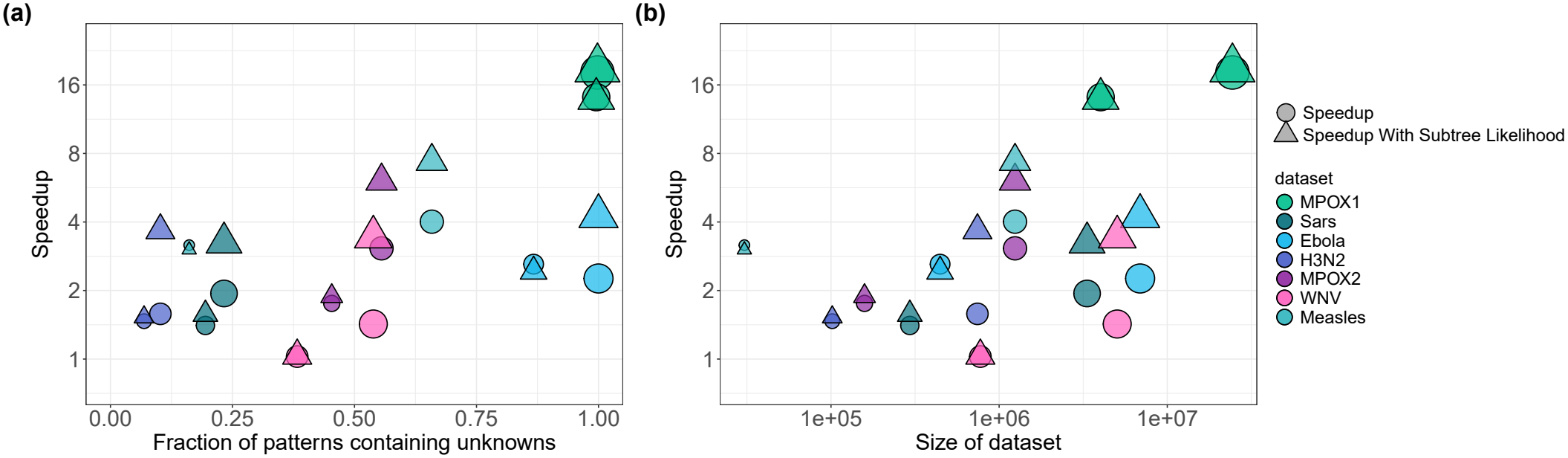
Relationship between speedup (seconds for BEAST2 core to sample 1 million iterations divided by seconds for mixedEMAT to sample 1 million iterations) and a) fraction of site patterns that contain unknowns and b) size of dataset (calculated as number of sequences * number of patterns). 1 represents equal speed between programs. Point shape corresponds to dataset. Size of points correlates with number of sequences and patterns in dataset. Circles correspond to analyses performed with mixedEMAT; triangles correspond to analyses performed with mixedEMAT and subtree likelihood implementation.

### Approximations

We created violin plots of several sampled parameters to compare complete genome mixedEMAT analyses to mixedEMAT analyses without mutation operators as well as mixedEMAT analyses on SNP-only data (analyses from Fig. 3). We corrected SNP-only clock rates by number of SNP sites divided by total number of sites in the genome. Parameter distributions were nearly identical between analyses with and without operators for all datasets except WNV due to a high number of mutations at WNV’s stationary state (Fig. S2a). Clock rates were considerably higher for SNP-only analyses than for analyses on complete genomes, even after correction (Fig. S2b). Population size, tree length, and tree height were lower for SNP-only analyses except for WNV, where tree height and tree length were higher (Fig. S2b).

**Figure S2:**
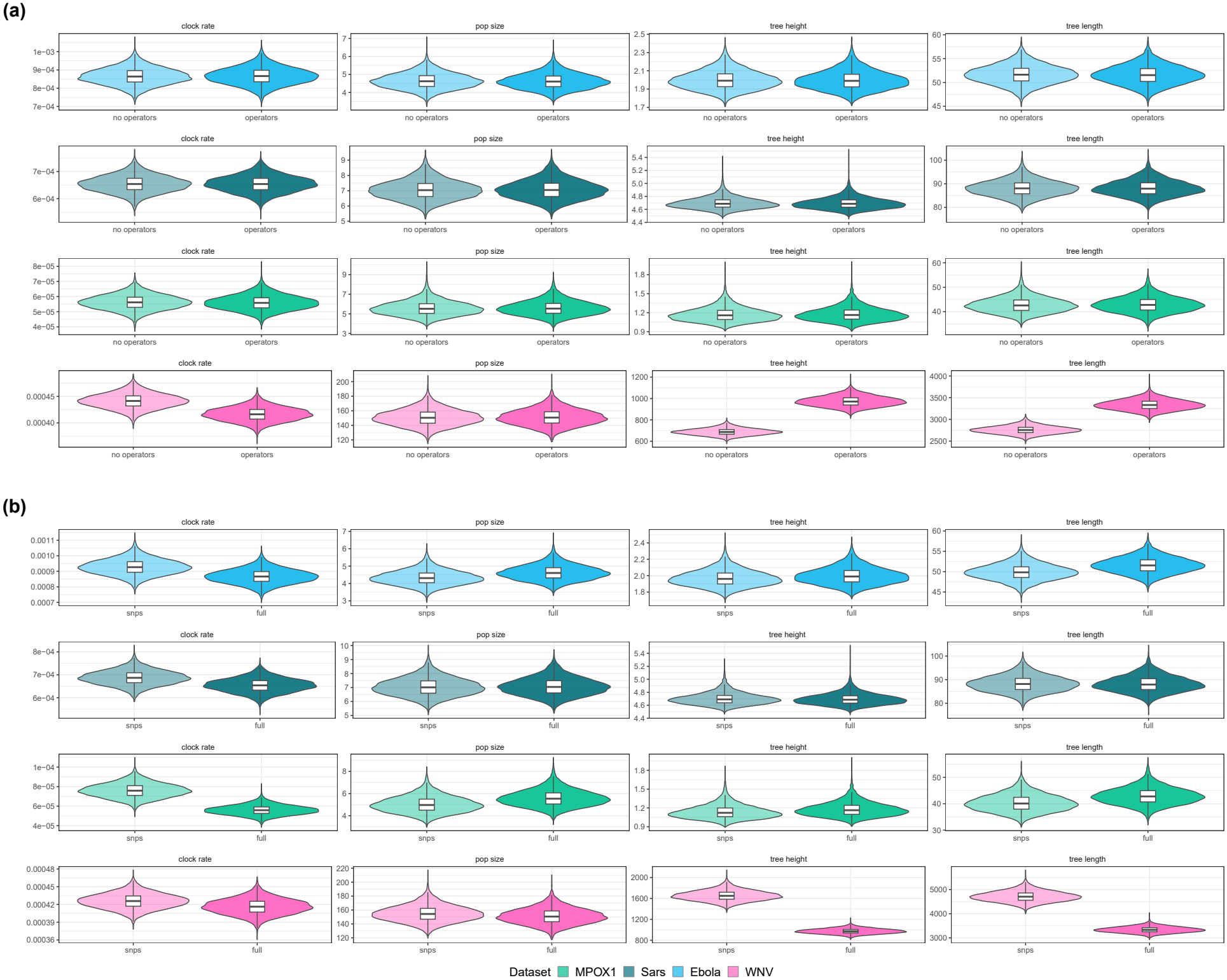
Violin plots of parameters for mixedEMAT analyses a) with and without mutation operators and b) complete genomes and SNP-only data. SNP clock rates include correction factor of number of SNP sites divided by number of sites in the genome.

### Delphy comparisons

We assessed the performance of mixedEMAT and BEAST2 core relative to Delphy. We simulated 10,000 site sequence data on 1,000 taxon trees using an HKY model with discrete 4-category gamma model of rate heterogeneity in seq-gen (Rambaut and Grassly, 1997) and masked about 4% of bases in blocks of 300 sites to mimic real data. We applied the following scaling factors to each dataset: 0.03, 0.05, 0.25, 0.6, 1.0, 1.3, 2.2, 3.0. We simulated data under each scaling factor twice using different tree topologies for each simulation. We obtained posterior samples from each simulated dataset by running mixedEMAT and BEAST2 core for 50 million iterations and Delphy for 50 billion iterations. We did not allow all analyses to run for the full number of iterations if they converged in fewer iterations. We used different numbers of iterations because one iteration in Delphy is considerably less work than one iteration in BEAST. We used the TargetedBeast package (Bouckaert et al., 2025) for mixedEMAT analyses to demonstrate mixedEMAT’s capabilities when combined with other BEAST2 packages. We performed comparable analyses on the following empirical datasets in Table. 1: MPOX1-576, MPOX2-733, SARS-1000, WNV-1000, H3N2-1000, Ebola-1000. (We ran Delphy for 100 billion iterations for the WNV data due to slow convergence.)

We assessed time for the slowest parameter to reach ESS of 100 for each program. We fixed burn-in to 10% of the run after convergence, but if the run was not stationary after burn-in samples were removed, we automatically detected burn-in up to stationarity. We discarded burn-in for ESS calculations but included burn-in time for time estimates. We included the following parameters in ESS analyses: population size, clock rate, kappa, gamma shape, tree height, tree length, likelihood, prior, and all frequency parameters. We assessed ESS with and without the discrete number of mutations parameter for mixedEMAT and Delphy. We also calculated number of parsimony-informative sites in each dataset as number of sites with at least two different states occurring in at least two different tips. This is the standard definition of parsimony-informative and differs from mixedEMAT’s definition. If a program did not reach ESS of 100 for all these parameters, we extrapolated time to convergence. Extrapolation may underestimate time to convergence for slow mixing datasets (in particular, Delphy at high numbers of parsimony-informative sites). We calculated speedup as time for program b to reach ESS of 100 divided by time for program a to reach ESS of 100. For the Delphy WNV analyses, we thinned the log file output to avoid inflated ESS values that come with densely sampled log files.

Delphy was the fastest program for the majority of the simulations but became the slowest program as the number of parsimony-informative sites increased (Fig. S3). Delphy converged faster than BEAST2 core for all empirical datasets except WNV. mixedEMAT converged faster than BEAST2 core for all empirical datasets. Delphy converged faster than mixedEMAT for all empirical datasets except WNV, though the magnitude of speed improvement was lower than the speed improvement of Delphy over BEAST2 core. These analyses demonstrate that, while Delphy is extremely fast for low-divergence datasets, it may become slower than BEAST2 core at high levels of divergence, while mixedEMAT shows speed advantages over BEAST2 core across a variety of datasets.

**Figure S3:**
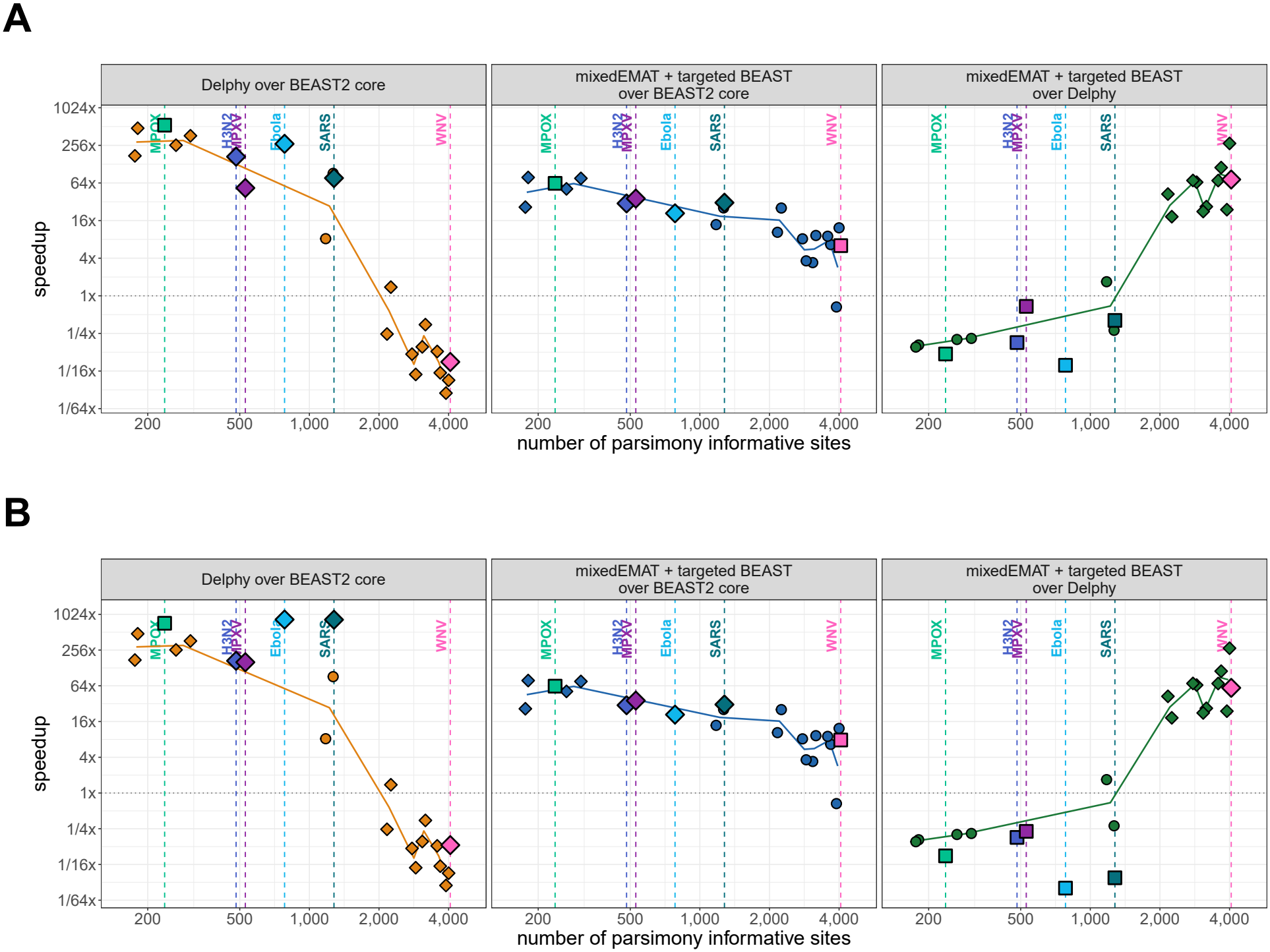
Speedup (time to reach ESS of 100) across simulations (small points) and empirical datasets (large points) for mixedEMAT, BEAST2 core, and Delphy for a) shared parameters, including number of mutations, and b) shared parameters, not including number of mutations. Diamonds indicate analyses where at least one run being compared did not converge, and we extrapolated time to convergence.

### Validation – Simulations

We simulated data on a tree with a monophyletic 8-taxon ingroup and two outgroups. We chose branch lengths of 0.0 for branches joining the outgroups to the rest of the tree. We chose this tree shape so outgroups would regularly move between the ingroup and outgroup during sampling, robustly testing mixedEMAT’s ability to sample different topologies. We simulated a 10000 site dataset under an HKY model with discrete 4-category gamma model of rate heterogeneity on these trees using seq-gen (Rambaut and Grassly, 1997). We performed one set of simulations using the entire simulated dataset, one set with 20% of bases masked randomly, and one set with 80% of bases masked randomly.

**Figure S4:**
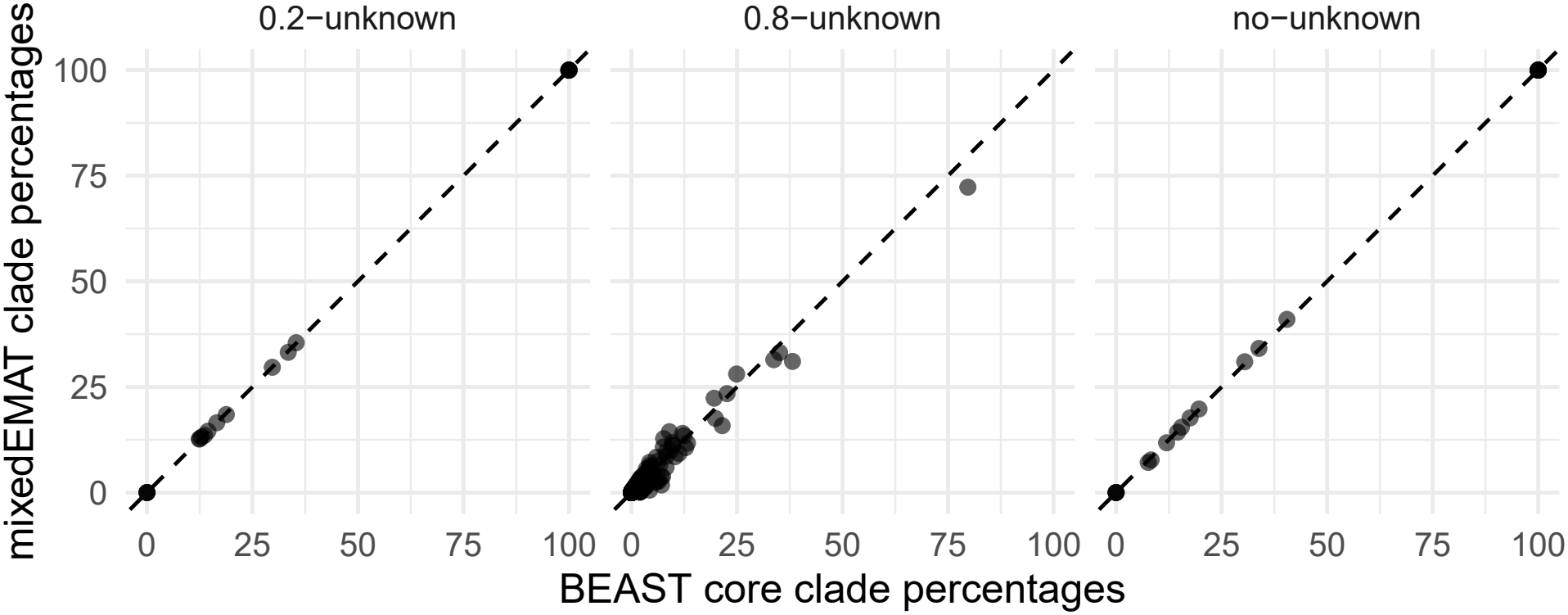
Topology validation. Axes represent percentage of trees sampled by each program containing each clade. Dashed diagonal lines represent equality between programs. Overlapping points are not jittered.

We performed comparable analyses using mixedEMAT and BEAST2 core and analyzed the proportion of samples containing different clades, removing the first 10% of the samples as burn-in. We performed each analysis 3 times, each with a different random number seed. mixedEMAT and BEAST2 core sampled each clade a comparable number of times, indicating mixedEMAT is correctly sampling the same posterior distribution as BEAST2 core (Fig. S4). There was slightly more variation in clade frequencies between mixedEMAT and BEAST2 core for the 0.8-unknown dataset due to low clade frequencies.

### Validation – Empirical

We plotted tip branch lengths from trees sampled by mixedEMAT and BEAST2 core for all analyses in Fig. 3 to verify both programs sample comparable tree sets (Fig. S5). Tip lengths were consistent between programs with the exception of a few points in the WNV dataset, likely due to slow mixing in mixedEMAT. These results verify programs are sampling the same distributions.

**Figure S5:**
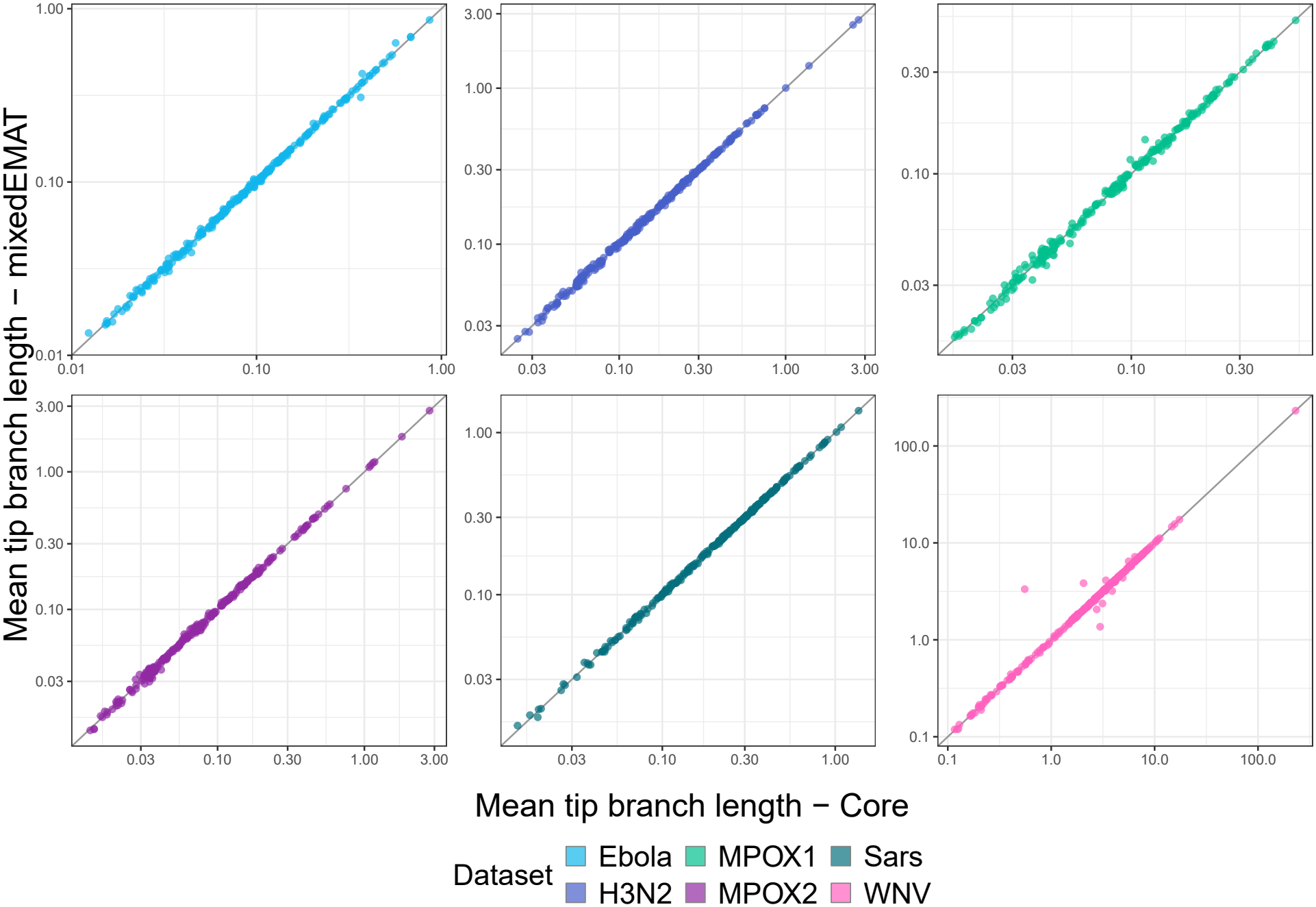
Validation for empirical analyses. Axes represent mean branch length for each tip sampled by both programs. Diagonal lines represent equality between programs. Overlapping points are not jittered.

### Likelihood

For a single site and branch with one mutation, the EMAT likelihood takes the form:

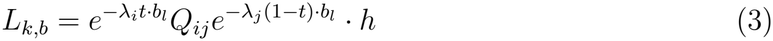

where *k* is the site, *b* is the branch, *λ*_*i*_ is the rate of moving away from current state *i, Q*_*ij*_ is the rate of moving from state *i* to state *j, t* is the mutation time as a fraction of total branch length, and *b*_*l*_ is branch length scaled by rate. If a site and branch have no mutations, the likelihood is reduced to the first term, a simple exponential function. We multiply the likelihood by an indicator variable, *h*, that is 0.0 if a site’s mutation history does not produce the sampled tip states and 1.0 if it does. If a branch ends in an unknown state at the site, it does not contribute to that site’s likelihood.

The likelihood for the entire tree is

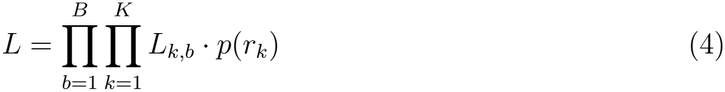

where *K* is the total number of parsimony uninformative sites, *B* is the total number of branches, and *r* is the root state.

### Closed Form Likelihood Formulas

For computational efficiency, we calculate the 0-mutation tree likelihood for each base and correct this likelihood to account for mutations as needed. For several scenarios, this can be accomplished with cheap closed-form expressions. All expressions are for a single site. Time runs from parent to child. Jacobian terms are not included here. Where *L*_*c*_ = the 0-mutation likelihood for the current state, *b*_*l*_ represents the length of the branch holding the mutation(s) (scaled by rate), *i* represents the starting state at the branch, *j* represents the ending state, *a* represents the intermediate state, *λ*_*n*_ represents the rate of moving away from state n, *k* represents the site, and *t* represents the mutation time as a fraction of total branch length, where *t*_1_ < *t*_2_ for multiple mutations:

*single mutation* –

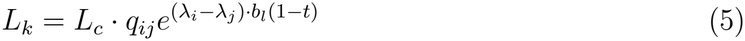

*two mutations on a single branch, mutation 2 ends in state different from state in which mutation 1 started* –

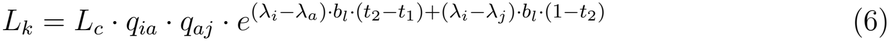

*two mutations on different tip branches* –

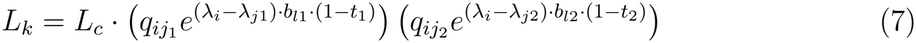

*two mutations one a single branch, mutation 2 ends in same state in which mutation 1 started* –

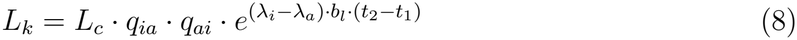

All other scenarios must traverse the tree to calculate the likelihood.

### Hastings Ratios

The Hastings Ratios for each operator are as follows, where *q*(*θ* | *θ*′) is the probability of the reverse move, and *q*(*θ*′ |*θ*) is the probability of the forward move. For readability, for branch, class, detour, triangle, and root flip operators, we only write *q*(*θ*′ | *θ*), as *q*(*θ* | *θ*′) is *q*(*θ*′ | *θ*) for the reverse move.

Gap length corresponds to the amount of branch length between the nearest two mutations on the branch. Parameter values may be different between forward and reverse moves. For a forward move, values are computed before the move; for a backward move, values are computed after the move. Terms may differ between operators. All branch lengths are scaled by rate.

Where:

*n*_*s*_ Number of sites the operator chooses from.

*n*_*m*_ Number of mutations eligible for the move.

*n*_*b*_ Number of branches eligible for the move.

*n*_*p*_ Number of mutation pairs eligible for the move.

*n*_*st*_ Number of base states.

*g* Gap length.

*g*_*l*_ Gap length left child.

*g*_*r*_ Gap length right child.

*g*_*p*_ Gap length parent.

*g*_*s*_ Gap length sister.

*g*_*t*_ Gap length target branch (target branch is branch mutation will be moved to).

*b*_*l*_ Length of chosen branch.

*b*_*lp*_ Branch length of mutation pair.

*t*_*l*_ Tree length.

*p*(*m*) Probability of the move. *p*(*m*) = 0.5 for all operators except for triangle, where *p*(*m*) = 0.25.

*Time Operator* –

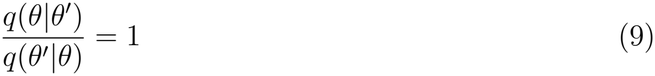

*Branch Operator* –

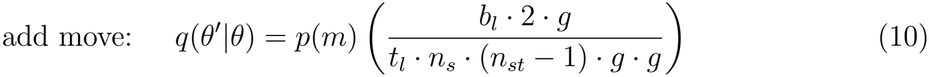

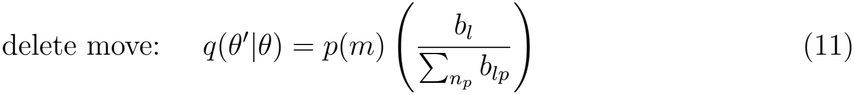

The factor of ‘2’ comes from the 2 new mutations added. A point is chosen randomly on a branch, and the gap length is relative to that point. 2 times are chosen uniformly within the gap length, then ordered, then assigned to each mutation. There are 2 ways to do this, hence the factor of ‘2’.

*Class Operator* –

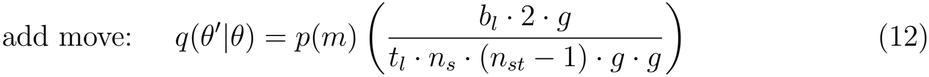

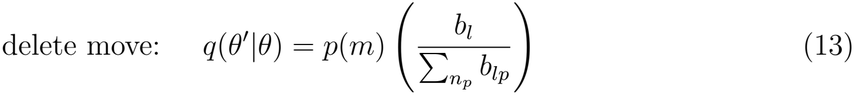

The factor of ‘2’ is derived in the same way as the branch operator.

*Detour Operator* –

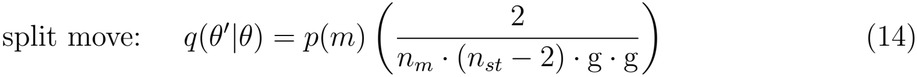

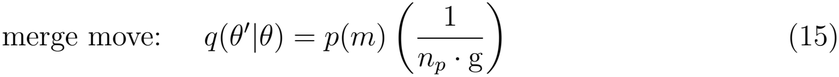

The factor of ‘2’ is derived as in the branch operator because two times are drawn uniformly and ordered.

*Triangle Operator* –

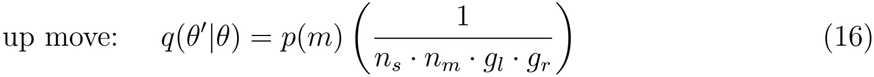

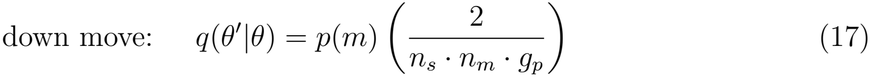

The factor of ‘2’ accounts for eligible pairs being counted twice.

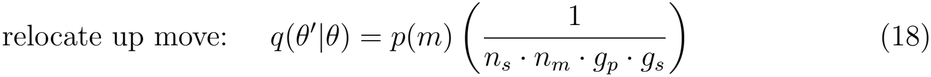

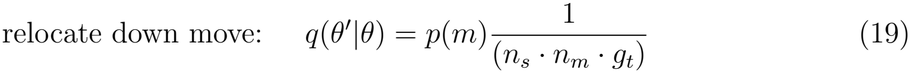

*Root Flip Operator* –

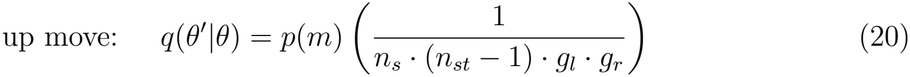

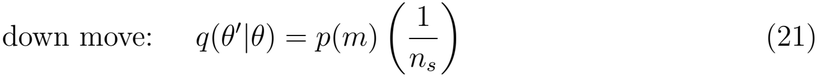

*Root Uniform Operator* –

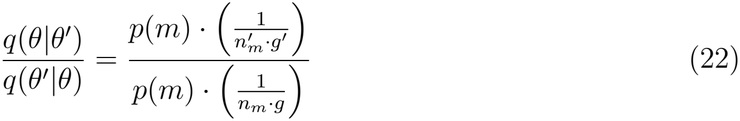

No operator may place a mutation on an unknown branch; such moves are rejected for all operators other than root flip and triangle. For root flip and triangle, proposals involving an unknown branch avoid placing a mutation on the unknown branch, and any terms involving the unknown branch are omitted from the Hastings ratio. For example, a root flip up proposal when one root child is an unknown branch will place the compensating mutation onto the known branch and omit the gap length term for the unknown child.

### Jacobian

We draw mutation times as fractions of branch lengths [0,1] (relative time) for compatibility with tree operators and transform them to absolute time. To account for this change of variable, we include a Jacobian term in the Metropolis-Hastings acceptance ratio.

Where *t* = relative mutation time [0,1], *l* = branch length (scaled by rate), and *m* = absolute mutation time:

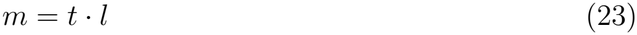

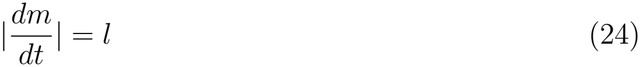

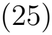

The Jacobian is therefore *l* for each mutation. This term cancels if mutations in the current and proposed state are on the same branch, and the branch length is unchanged between states. This term differs between states if a mutation moves to a different branch, an operator changes the length of a branch containing a mutation, or a mutation is added or removed. In the code, we include this factor in the likelihood term for each mutation. The reported log likelihood is therefore log likelihood + log Jacobian and should not be used, for example, to estimate marginal likelihoods.

## Notes

https://github.com/amilkey1/mixedEMAT-scripts

### Competing Interest Statement

The authors have declared no competing interest.

## Reference

Ayres, D. L., Cummings, M. P., Baele, G., Darling, A. E., Lewis, P. O., Swofford, D. L., Huelsenbeck, J. P., Lemey, P., Rambaut, A., and Suchard, M. A. 2019. BEAGLE 3: Improved performance, scaling, and usability for a high-performance computing library for statistical phylogenies, Systematic Biology, 68(6), 1052–1061. 10.1093/sysbio/syz020

Baele, G., Ji, X., Hassler, G. W., McCrone, J. T., Shao, Y., Zhang, Z., Holbrook, A. J., Lemey, P., Drummond, A. J., Rambaut, A., and Suchard, M. A. 2025. BEAST X for Bayesian phylogenetic, phylogeographic and phylodynamic inference, Nature Methods, 22(8):1653–1656. 10.1038/s41592-025-02751-x

Bouckaert, R., Vaughan, T. G., Barido-Sottani, J., Duchêne, S., Fourment, M., Gavryushkina, A., Heled, J., Jones, G., Kühnert, D., de Maio, N., Matschiner, M., Mendes, F. K., Müller, N. F., Ogilvie, H., du Plessis, L., Popinga, A., Rambaut, A., Rasmussen, D., Siveroni, I., Suchard, M. A., Wu, C.-H., Xie, D., Zhang, C., Stadler, T., and Drummond, A. J. 2019. BEAST 2.5: An advanced software platform for Bayesian evolutionary analysis, PLOS Computational Biology, 15(4):e1006650. 10.1371/journal.pcbi.1006650

Bouckaert, R. 2022. An efficient coalescent epoch model for Bayesian phylogenetic inference, Systematic Biology, 71(6), 1549–1560. 10.1093/sysbio/syac015

Bouckaert, R., Weidemüller, P. H., Esquivel Gomez, L. R., and Müller, N. F. 2025. Improving the scalability of Bayesian phylodynamic inference through efficient MCMC proposals, bioRxiv, 2025-06. 10.1101/2025.06.18.660471

Felsenstein, J. 1973. Maximum likelihood and minimum-steps methods for estimating evolutionary trees from data on discrete characters, Systematic Biology, 22(3), 240–249. 10.1093/sysbio/22.3.240

Felsenstein, J. 1981. Evolutionary trees from DNA sequences: a maximum likelihood approach. Journal of Molecular Evolution, 17(6), 368–376. 10.1007/BF01734359

Gangavarapu, K., Ji, X., Shao, Y., Lemey, P., Rambaut, A., Baele, G., and Suchard, M. A. 2026. BEAGLE 4.1: A high-performance library for computation on phylogenetic trees across diverse parallel architectures, arXiv preprint. 10.48550/arXiv.2606.27607

Hastings, W. K. 1970. Monte Carlo sampling methods using Markov chains and their applications. Biometrika, 57(1), 97–109. 10.1093/biomet/57.1.97

Höhna, S., Landis, M. J., Heath, T. A., Boussau, B., Lartillot, N., Moore, B. R., Huelsenbeck, J. P., and Ronquist, F. 2016. RevBayes: Bayesian phylogenetic inference using graphical models and an interactive model-specification language. Systematic Biology, 65(4):726–736. 10.1093/sysbio/syw021

Kobert, K., Stamatakis, A., and Flouri, T. 2017. Efficient detection of repeating sites to accelerate phylogenetic likelihood calculations. Systematic Biology, 66(2):205–217. 10.1093/sysbio/syw075

Kosakovsky Pond, S. L., and Muse, S. V. 2004. Column sorting: Rapid calculation of the phylogenetic likelihood function. Systematic Biology, 53(5):685–692. 10.1080/10635150490522269

Leaché, A. D., and Oaks, J. R. 2017. The utility of single nucleotide polymorphism (SNP) data in phylogenetics. Annual Review of Ecology, Evolution, and Systematics, 48:69–84. 10.1146/annurev-ecolsys-110316-022645

Müller, N. F., and Bouckaert, R. 2020. Adaptive Metropolis-coupled MCMC for BEAST 2. PeerJ, 8:e9473. 10.7717/peerj.9473

Rambaut, A. and Grassly, N.C. 1997. Seq-Gen: An application for the Monte Carlo simulation of DNA sequence evolution along phylogenetic trees. Computer Applications in the Biosciences 13:235–238. https://pubmed.ncbi.nlm.nih.gov/9183526/

Ronquist, F., Teslenko, M., van der Mark, P., Ayres, D. L., Darling, A., Höhna, S., Larget, B., Liu, L., Suchard, M. A., and Huelsenbeck, J. P. 2012. MrBayes 3.2: Efficient Bayesian phylogenetic inference and model choice across a large model space, Systematic Biology 61(3):539–542. 10.1093/sysbio/sys029

Suissa, J. S., De La Cerda, G. Y., Graber, L. C., Jelley, C., Wickell, D., Phillips, H. R., Grinage, A. D., Moreau, C. S., Specht, C. D., Doyle, J. J., and Landis, J. B. 2024. Data-driven guidelines for phylogenomic analyses using SNP data. Applications in Plant Sciences, 12(6), e11611. 10.1002/aps3.11611

Shao, Y., Suchard, M. A., Rambaut, A., Ji, X., Lemey, P., Vasylyeva, T. I., and Baele, G. 2026. Parallel algorithms for phylogenetic inference under a structured coalescent approximation. PNAS, 123(18), e2602412123. 10.1073/pnas.2602412123

Taouk, M. L., Featherstone, L. A., Taiaroa, G., Seemann, T., Ingle, D. J., Stinear, T. P., and Wick, R. R. 2025. Exploring SNP filtering strategies: The influence of strict vs soft core. Microbial Genomics, 11(1), 001346. 10.1099/mgen.0.001346

Turakhia, Y., Thornlow, B., Hinrichs, A. S., De Maio, N., Gozashti, L., Lanfear, R., Haussler, D., and Corbett-Detig, R. 2021. Ultrafast sample placement on existing tRees (UShER) enables real-time phylogenetics for the SARS-CoV-2 pandemic. Nature Genetics, 53(6), 809–816. 10.1038/s41588-021-00862-7

Varilly, P., Schifferli, M., Yang, K., Cronan, P., Specht, I., Burcham, T., Glennon, O., Jacks, O., Laning, E., Marrs, L., Oba, K., Yeung, S., Zhao, K. W., Parker, E., Omah, I., Pekar, J. E., Luebbert, L., Andersen, K. G., Park, D. J., Schaffner, S. F., MacInnis, B. L., Happi, C., Lemieux, J. E., Ozonoff, A., Mitzenmacher, M., Fry, B., and Sabeti, P. C. 2026. Scalable near-real-time Bayesian phylogenetics for outbreaks with Delphy, Nature, 658, 747–756. 10.1038/s41586-026-11012-6

